# RNA Determinants of Promoter-Proximal Pausing at the HIV-1 LTR: Dissecting the Contributions of Nucleotide Sequence and Secondary Structure

**DOI:** 10.64898/2026.12.11.773466

**Authors:** Shi Yu William Guo, Trinidad Kellemen Ostoic, Megan Ken

## Abstract

Promoter-proximal pausing (PPP) of RNA polymerase II (RNAPII) is a central checkpoint in metazoan transcription and is crucial host cell machinery that HIV uses for genomic transcription. The protein and chromatin contributions to pausing are well described, but the contribution of the nascent RNA itself, including to what extent pausing is driven by nucleotide sequence vs. secondary structure and by which precise mechanisms, remains ambiguous. Here we used a quantitative Tat-dependent HIV-1 LTR dual luciferase reporter assay to dissect the RNA determinants of PPP in the cellular context. By varying the number of unstructured nucleotides transcribed before the HIV transactivation response element (TAR) RNA, we found that unphosphorylated RNAPII is intrinsically unprocessive, with reporter signal decreasing steadily as linker length increased from 0 to 400 nt. A recently described 18-nt super pause sequence (SPS) induced measurable pausing when placed upstream of TAR but produced no detectable additional pausing when placed downstream. Using tandem stem loop constructs, we show that TAR does not impede RNAPII once it has been activated, and that TAR-induced pausing is not absolute: a fraction of unactivated RNAPII reads through. The same pausing behavior was observed for the RRE and for a reversed TAR stem loop, indicating that it is a general property of structured RNA rather than a unique feature of TAR. Together these results argue that sequence motifs have a modest contribution to PPP in the context of HIV and RNA secondary structure is the dominant RNA determinant of pausing in this system.

## Introduction

Transcription by RNA polymerase II (RNAPII) in metazoans is not regulated solely at the point of initiation [1–3]. At a large fraction of genes, RNAPII initiates, transcribes 20–60 nucleotides, and then enters a stable paused state a short distance downstream of the transcription start site (TSS) [4–6]. This phenomenon, termed promoter-proximal pausing (PPP), converts the transition into productive elongation into a separate, rate-limiting regulatory step, and allows a gene to be held in a poised configuration from which it can be activated rapidly [3,7]. The protein and chromatin contributions to this checkpoint are comparatively well understood [8]. The negative elongation factor (NELF) [9] and DRB sensitivity-inducing factor (DSIF) [10] complexes engage the early elongation complex and stabilize the paused state [11], while the +1 nucleosome presents a physical barrier to the advancing polymerase [12]. Escape from the pause requires the positive transcription elongation factor b (P-TEFb) [13], a complex of predominantly CDK9 and Cyclin T1, which phosphorylates Ser2 of the RNAPII C-terminal domain together with NELF and DSIF, converting the polymerase into a processive elongating enzyme [14,15]. This complex, together with additional necessary factors, is termed the human super-elongation complex (SEC) [16,17].

HIV-1 utilizes this mammalian checkpoint: its transactivator Tat binds P-TEFb in a preformed Tat:SEC complex and is recruited to the nascent viral RNA, releasing paused RNAPII and greatly increasing transcription of the provirus [18,19]. Immediately after initiation at the LTR, RNAPII transcribes the trans-activation response element (TAR), a 59-nucleotide stem loop that folds co-transcriptionally at the 5′ end of every viral transcript and then pauses. In vitro probing of paused complexes indicates that the nascent transcript at this position is initially folded as a pause hairpin that then rearranges into TAR [20] (Figure 1A). In the absence of the viral transactivator protein Tat, the great majority of polymerases remain paused and the provirus produces only short abortive transcripts, which constitutes the transcriptional state that underlies proviral latency [21–23]. Tat resolves this by binding the TAR UCU bulge together with Cyclin T1, thereby delivering P-TEFb directly to the paused polymerase that transcribed the element [17,24,25]. Deletion of the UCU bulge uncouples the two functions of TAR: the ΔUCU stem loop still forms, but it can no longer recruit the Tat–P-TEFb complex and therefore cannot release the pause it helps to impose [25,26] (Figure 1A). This separability makes TAR an unusually tractable handle for asking what the nascent RNA itself contributes to pausing.

**Figure 1.**
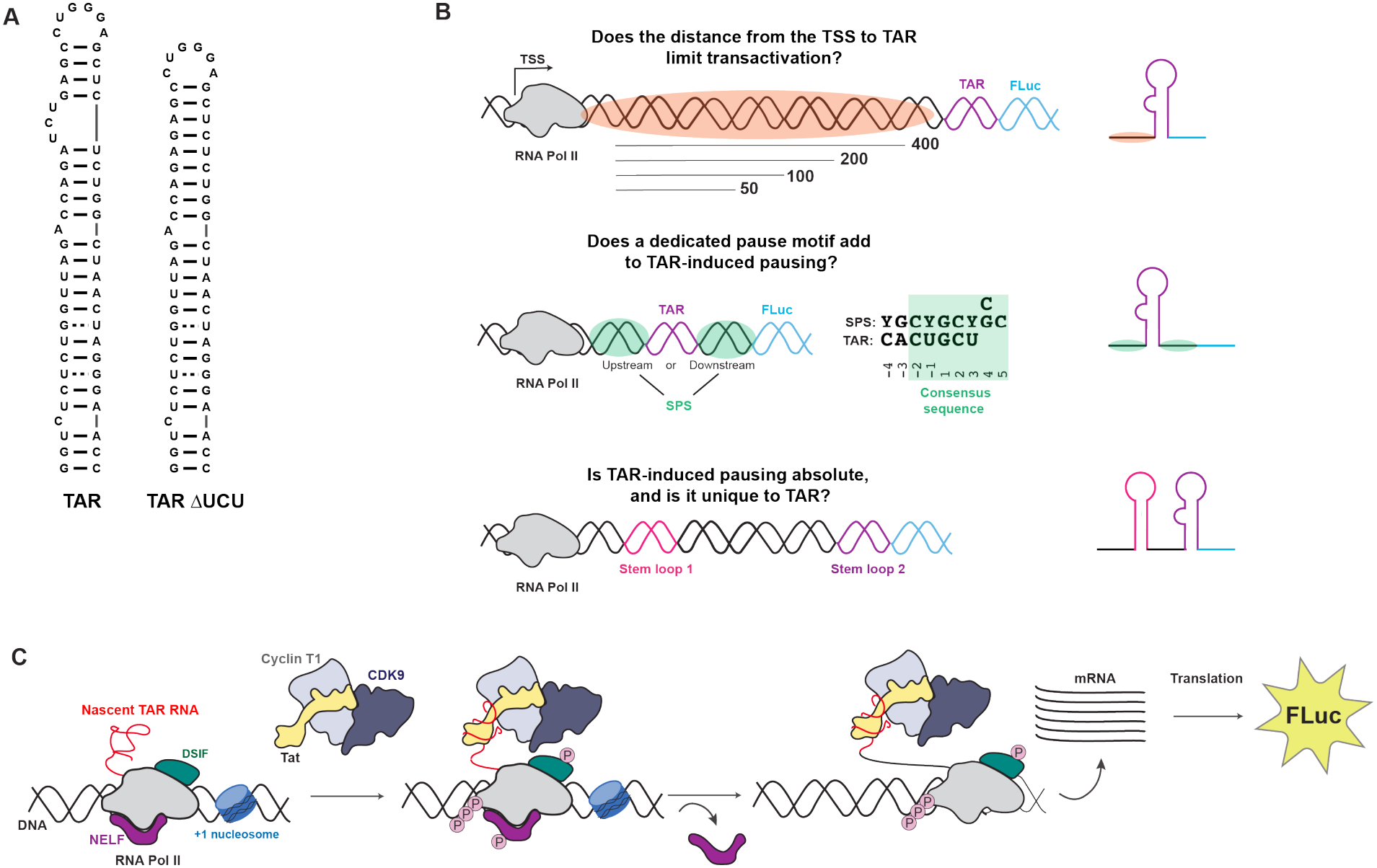
Investigations into the RNA determinants of promoter-proximal pausing in the context of the TAR stem loop. (**a**) Schematic showing the sequence and secondary structure of the wild-type TAR stem loop and the ΔUCU mutant with the UCU bulge deleted. (**b**) Schematic showing the different parts of the TAR stem loop that are mutated in the various constructs being tested in the subsequent experiments. (**c**) Schematic showing the multi-step Tat-dependent transactivation. Shortly after RNA RNAPII has transcribed TAR, it will pause. In the process of pausing, host negative elongation factors NELF and DSIF can also bind to RNAPII, stabilizing the pause. Tat recruits the host P-TEFb complex comprising Cyclin T1 and CDK9, and the entire complex binds to TAR. This brings CDK9 into proximity of the paused RNAPII, allowing the former to phosphorylate RNAPII and the negative elongation factors. The activated RNAPII can then resume transcription of the downstream genes. In the dual luciferase assay, this would be the firefly luciferase (FLuc) reporter gene, and the luminescence that it produces serves as the readout for the assay.

Pausing could in principle be specified by the nucleotide sequence being threaded through the RNAPII active site [27,28], by the secondary structure that the emerging transcript adopts in and beyond the RNA exit channel [20,29], or by some combination of the two [30], and the existing literature supports both possibilities without clearly separating them. Recent high-throughput mapping of pause sites across mammalian genes has identified a short super pause sequence (SPS) motif that appears to arrest RNAPII by driving the active site into an unproductive, “sidetracking” conformation [31]. Notably, the 3′ end of this motif shares close homology with the lower stem of TAR, and the motif shares with TAR-induced pausing a requirement for an incoming guanosine ribonucleotide at the +1 position [20]. At the same time, the structured character of TAR has long been argued to be the operative feature, and it is not known whether the element acts only on the early, unphosphorylated polymerase or whether it can also impede an already activated one, nor whether the pause it imposes is imposed on every polymerase or only on a fraction of them (Figure 1B).

Here we set out to separate these contributions systematically. We adapted a Tat-dependent, quantitative HIV-1 LTR-driven dual luciferase reporter assay in which the processivity of RNAPII across a defined RNA element is read out directly as firefly luciferase luminescence [26,32] (Figure 1C). We used this to vary, one at a time, the length of unstructured sequence transcribed before TAR, the presence and position of the SPS motif relative to TAR, and the number, order and identity of structured elements in the transcript. We find that unphosphorylated RNAPII is intrinsically unprocessive even in the absence of any structure, that the SPS motif contributes detectably to pausing only when it precedes TAR, that TAR cannot impede a polymerase that has already been activated, that the pause TAR imposes is substantial but not absolute, and that unrelated stem loops induce RNAPII pausing in much the same way. Taken together, these results indicate that while proviral DNA sequence has a role in PPP, it is RNA secondary structure in the promoter-proximal window, and specifically the lower stem of TAR, is the principal RNA determinant of pausing at the HIV-1 LTR.

## Results

### Transactivation is Dependent on the Number of Nucleotides Between the Transcription Start Site and TAR

To determine the processivity, and hence pausing behavior, of RNAPII, we adapted a dual luciferase assay as outlined in previous studies [26,32] and in the Methods section. Briefly, the RNA sequence of interest was tested in a Tat-dependent HIV-1 LTR-driven firefly luciferase (FLuc) reporter assay (Figure 1C). FLuc was introduced downstream of our sequence of interest and, as such, the processivity of RNAPII is a function of the detected luminescence produced by the FLuc reporter gene. After normalizing for transfection efficiency and the level of Tat-independent activity for each sequence of interest (see Methods), we get a quantitative value that is directly proportional to the free energy of transactivation, which we term ΔG_Tat-dependent_ [26].

Given that PPP could be both nucleotide sequence-dependent as well as RNA secondary structure-dependent, we first investigated how the processivity of unactivated (Ser2-unphosphorylated) RNAPII was affected by the number of nucleotides it has to transcribe. A previous group investigated the same question but only tested up to a maximum of 88 nt [33]. Expanding upon this, we introduced an increasing number of nucleotides, from 0 nt to 400 nt, between the transcription start site (TSS) and the TAR-FLuc open reading frame (ORF) (Figure 2A). These sequences were predicted not to fold into substantial RNA secondary structures, ensuring that any effects observed would not be due to interference from RNA base-pairing. We hypothesized that unactivated RNAPII would have decreasing processivity with sequence length prior to TAR, and that any RNAPII molecules that stall prior to transcribing TAR would be unable to recruit Tat:SEC and thus remain stalled. Indeed, we found that the highest signal (lowest ΔG_Tat-dependent_) was obtained for the construct with no nucleotides between the TSS and TAR-FLuc ORF. The signal decreased by roughly 30% with even a short 50 bp linker, and the decrease in signal was proportionate to increasing linker length for the additional constructs (Figure 2B). This result shows that prior to transactivation RNAPII has a limited number of bases it can transcribe before stalling or falling off the template, and that this occurs soon after transcription initiates at the TSS. Furthermore, in order to ensure that the results were not sequence dependent, we repeated the experiment with a different sequence for both the 50 nt and 100 nt linker constructs and observed that while the absolute levels of transcription were different, the overall pattern remained the same (Figure 2C), with there being a drop in signal from the 0 nt to the 50 nt to the 100 nt linker.

**Figure 2.**
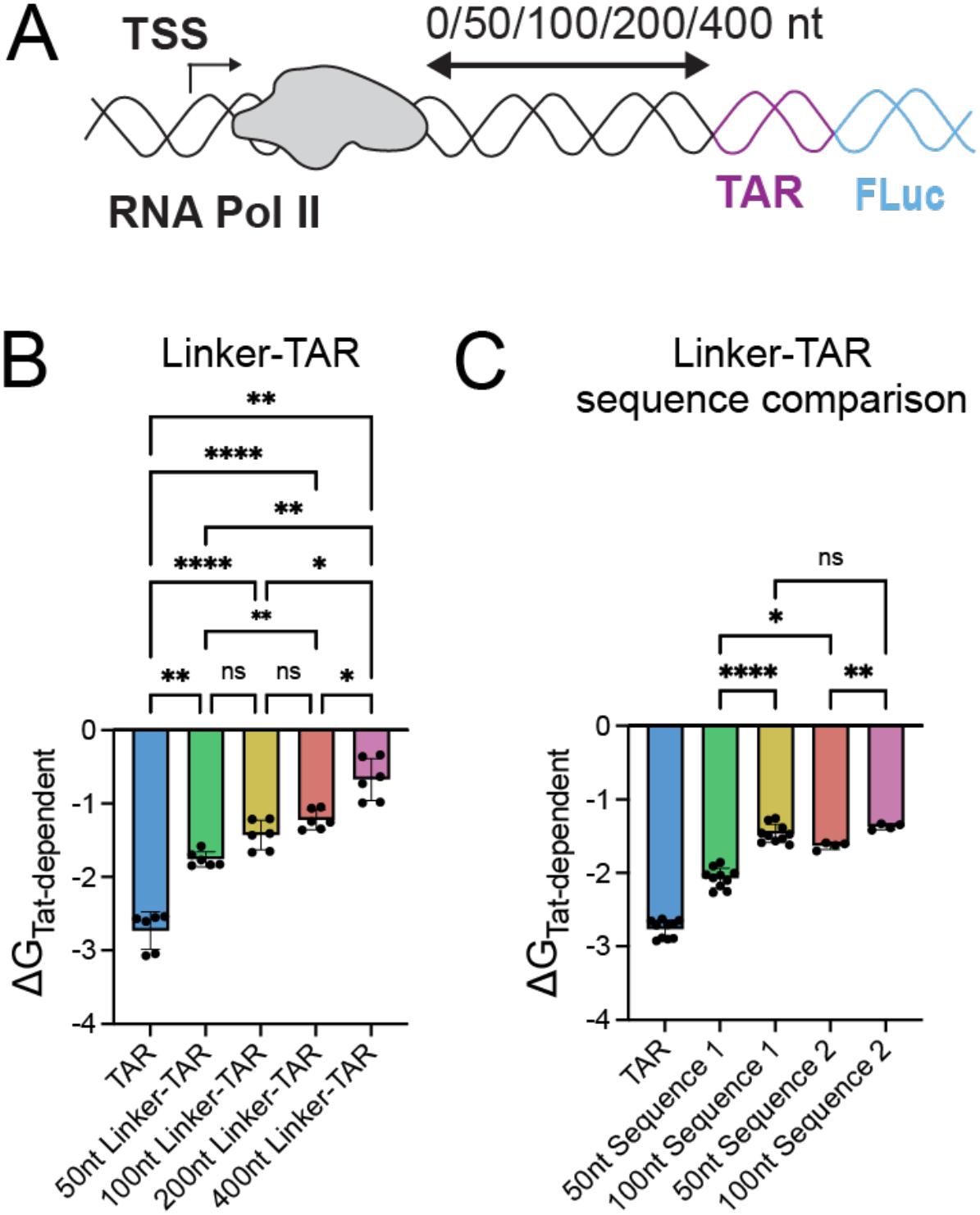
Detected level of luminescence signal decreases with increasing number of transcribed nucleotides before TAR. (**a**) Different lengths of linker sequences were introduced before TAR and the FLuc reporter gene, ranging from 0 nt to 400 nt. The linker sequence was derived from the prokaryotic ccdB gene. (**b**) Tat-dependent transactivation assay for the constructs with varying linker lengths. HEK293T cells were transfected with the Linker-TAR-FLuc reporter plasmid and an RLuc internal control in the presence (+Tat) or absence (−Tat) of a Tat expression plasmid. Reported values are the ΔG_Tat-dependent_ values calculated using the formula 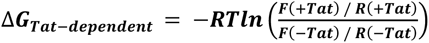 with units *kcal mol*^−1^. (**c**) Sequence 1 and sequence 2 are both predicted to have no significant secondary structures. Sequence 1 was derived from the prokaryotic ccdB gene while sequence 2 was predicted to have no significant secondary structure. Data are mean ± s.d. from three independent experiments. Statistical significance between constructs was determined using repeated-measures ANOVA. * p < 0.05, ** p < 0.01, **** p < 0.0001, (ns) not significant.

### The Super Pause Sequence (SPS) has a Modest Effect on Pausing When Placed Upstream, but not Downstream, of TAR

Given the effect sequence had on RNAPII processivity, we asked whether there are specific RNA sequence motifs that induce pausing. A preprint released earlier this year developed a high-throughput method for mapping PPP sites in mammalian genes and identified an 18 nt RNA super pause sequence (SPS) motif that induces pausing by adopting a “side-tracked” unprocessive conformation in the active site of RNAPII [31]. Interestingly, even though the study was done using only mammalian genes to identify metazoan pausing motifs, the identified SPS shared a region of striking homology at the 3′ end (−4 to +3) with the lower stem of TAR (Figure 3A). Furthermore, a key feature of the SPS is the requirement for an incoming guanosine ribonucleotide in the active site (position +1 in the schematic) of RNAPII, which was independently discovered in a previous study on TAR-induced PPP [20]. As such, we were interested in whether the SPS could enhance pausing in combination with TAR, or even induce pausing by itself in our system.

**Figure 3.**
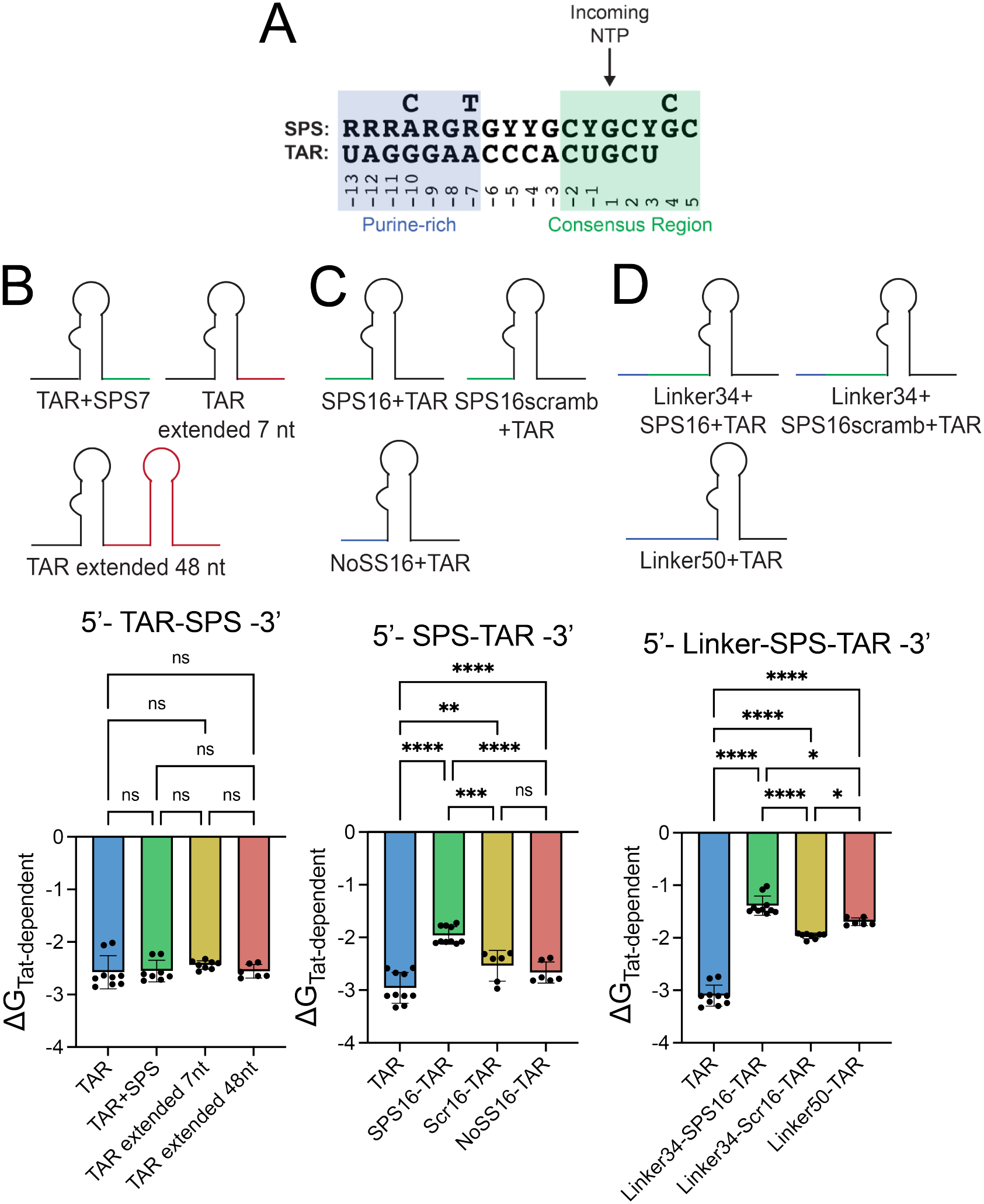
The SPS sequence induces PPP to some extent when introduced upstream of the TAR stem loop. (**a**) The region of shared homology between the −4 to +3 site of SPS and the lower stem of TAR. The effects of SPS on PPP were tested with it introduced downstream of TAR (**b**), upstream of TAR (**c**), and in between a linker sequence and TAR (**d**). The schematic of the constructs used, and the results of the Tat-dependent transactivation assays, are shown. The linker sequence was predicted to have no significant secondary structure. Data are mean ± s.d. from three independent experiments. Statistical significance between constructs was determined using mixed effects analysis (REML). * p < 0.05, ** p < 0.01, *** p < 0.001, **** p < 0.0001, (ns) not significant. R, purines; Y, pyrimidines; Scr, scrambled sequence; NoSS, no secondary structure.

The native TAR sequence with homology to SPS is close to the RNAPII pausing site in TAR-induced PPP, covering the 3’ end of TAR’s lower stem as well as nucleotides in the 5’ end of the PolyA stem. As our original TAR-FLuc plasmid only contained the TAR stem, we did not capture the full region of homology that the native sequence contains with out initial experiments. We first tested the synergy of the two pause factors, the native TAR stem loop and this newly discovered SPS. In our first construct we introduced the homologous 7 nt region of SPS downstream of the TAR stem loop. In two other separate constructs, the TAR sequence was extended to include the next 7 or 48 nt of cognate TAR sequence (Figure 3B). Given that the TAR stem loop also serves the function of recruiting the Tat:SEC complex that phosphorylates and activates the paused RNAPII, we expect that a stronger pause signal 3’ of TAR will correspond with a longer RNAPII residence time, increased recruitment of Tat:SEC, and higher luminescence readout. All three constructs resulted in signal that was comparable with the original TAR stem loop alone, suggesting that none of them further contributed to PPP. However, an alternative explanation is that the secondary structure of the TAR stem loop alone is responsible for most of the pausing effect, and true contributions to PPP from the sequence motifs are so comparatively small that they are not distinguished by our assay.

In order to better isolate and observe the potential contributions of the SPS to PPP, we designed new constructs that introduced SPS to the 5′ end of the TAR stem loop. The first construct contained the first 16 nt of SPS while the second and third constructs served as the negative controls, with the former scrambling the SPS while conserving the nucleotide composition, and the latter containing 16 nt of an unrelated sequence. In contrast to the previous experiment, we hypothesize that a stronger pause signal in this position will correspond with a lower luminescence readout (higher ΔG_Tat-dependent_ ). This is because RNAPII would be paused before it transcribes the TAR stem loop, meaning that the Tat:SEC complex cannot be recruited to rescue the pause. When we performed the experiment the two negative controls had similar levels of signal to one another, both with a very slightly lower transactivation activity than WT-TAR. The SPS16-TAR construct showed even lower activity than the length-matched negative controls, suggesting that the SPS sequence itself is responsible for the modest induced pausing observed (Figure 3C). Given that the number of transcribed nucleotides also affects the processivity of RNAPII, we repeated this experiment by approximating the number of nucleotides in the original TAR stem loop and introduced 34 nt before the SPS sequence. As before, we also included two negative controls with either the scrambled SPS sequence or a matching number of unrelated nucleotides. This updated experiment corroborated the previous result, with the SPS sequence resulting in lower transactivation signal than the length-matched controls (Figure 3D). Taken together these results suggest that while SPS does have a modest ability to affect pausing in the context of the HIV-1 LTR, as seen when placing SPS 5’ of TAR, it is likely that RNA secondary structure is playing the primary role in PPP of the HIV genome. The striking homology of the native TAR sequence to this newly discovered PPP may also suggest that the TAR sequence evolved to make use of the mechanisms by which SPS contributes to RNAPII pausing, but further experiments would be needed to demonstrate this definitively.

### The TAR Stem Loop Is Unable to Hinder RNAPII Processivity After Transactivation

While it is known that TAR is important for inducing PPP of unprocessive RNAPII [20,34], we were interested in whether TAR could also induce pausing of activated (Ser2 phosphorylated) RNAPII that had reached the elongation phase. To answer this question, we designed a series of constructs that contain two stem loops (Figure 4A,C), each of which was one of two versions of the TAR stem loop. One is the wild-type (WT) TAR stem loop that is capable of both pausing and recruiting the Tat–SEC complex necessary for releasing the pause, while the other is the TAR stem loop with the UCU bulge deleted (ΔUCU). This bulge is essential for the recruitment of the Tat–SEC complex [17,24,25,35] and without it, we hypothesize that the ΔUCU TAR stem loop is only capable of pausing RNAPII and not releasing the pause. These double TAR constructs allow us to investigate the effects of the TAR stem loop secondary structure on the processivity of RNAPII.

**Figure 4.**
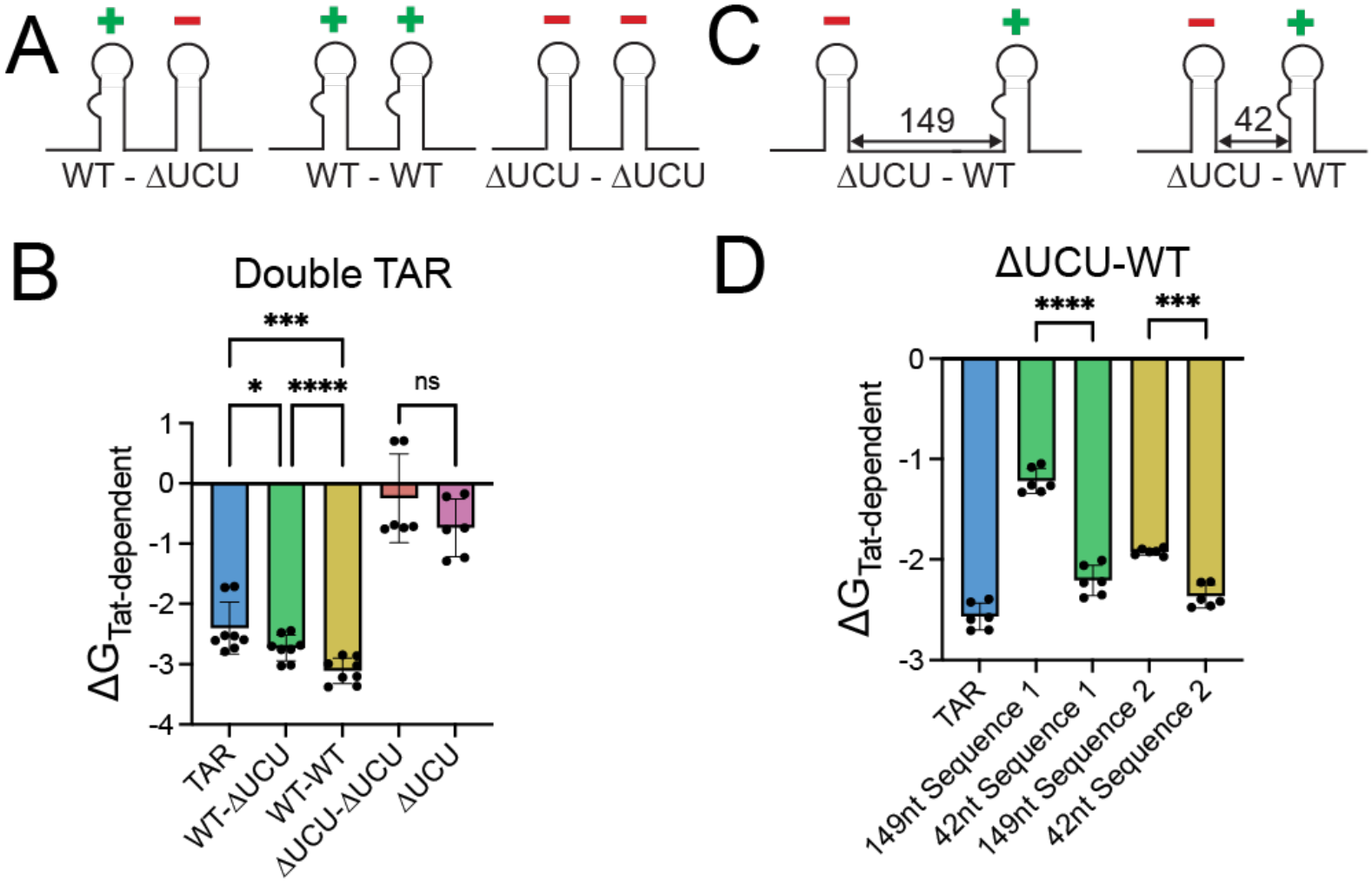
The TAR stem loop is unable to hinder the processivity of an activated RNAPII, and the pausing induced by TAR is also not absolute. (**a,c**) Schematic showing the double TAR constructs tested with the expected effect of each TAR stem loop on RNAPII processivity shown as either positive (+) or negative (−). (**b**) Differences between the WT-ΔUCU, WT-WT and ΔUCU-ΔUCU constructs with the TAR and ΔUCU controls. Data are mean ± s.d. from three independent experiments. Statistical significance between constructs was determined using mixed-effects analysis (REML). (**d**) Differences between the ΔUCU-WT constructs with either 42 nt or 149 nt between the two stem loops. The results using two different sequences for the linker are shown. Sequence 1 was derived from the maltose-binding protein gene while sequence 2 was predicted to have no significant secondary structure. Data are mean ± s.d. from three independent experiments. Statistical significance between constructs was determined using repeated-measures one-way ANOVA. * p < 0.05, *** p < 0.001, **** p < 0.0001, (ns) not significant.

To answer whether TAR could induce pausing of activated RNAPII in the elongation phase, we used a 5′-WT TAR–ΔUCU TAR-3′ construct (Figure 4A). The first stem loop will both induce pausing and activate RNAPII while the second stem loop will only serve as a potential roadblock for the activated RNAPII. We found that the 5′-WT TAR–ΔUCU TAR-3′ construct demonstrated similar levels of transactivation to the WT TAR construct alone, suggesting that once RNAPII has reached the elongation phase it is capable of transcribing through downstream stem loops without stopping (Figure 4B). As a negative control, we show that the construct with a singular ΔUCU TAR stem loop has much lower transactivation activity than the singular WT TAR construct, in agreement with the fact that the ΔUCU construct is unable to activate RNAPII. This result is in quantitative agreement with previous studies [26]. We also studied 5′-WT–WT-3′ and 5′-ΔUCU–ΔUCU-3′ constructs (Figure 4A). The latter showed similarly low levels of signal compared to the singular ΔUCU construct, while the former resulted in higher signal compared to the singular WT TAR construct (Figure 4B). We hypothesize this is because the singular ΔUCU construct is almost completely congruous with the basal Tat-independent transactivation activity, so adding additional ΔUCU stem loops cannot decrease signal further. The significantly higher transactivation activity from the double WT TAR, however, indicates that a singular WT TAR stem loop does not reach maximal transactivation activity on its own.

### The TAR Stem Loop Hinders the Processivity of Most but Not All Unactivated RNAPII

We hypothesized that higher transactivation activity in the double WT TAR construct is due to the first WT TAR stem loop not inducing PPP for all RNAPII molecules; some were able to escape being paused and continue transcribing. However, these escaped RNAPII are still unphosphorylated and will not be in the processive state and, as such, will have a higher chance of pausing downstream of the TAR stem loop where the Tat:SEC complex cannot reach and activate the RNAPII. Thus, when there are two WT TAR stem loops, the downstream TAR stem loop can potentially serve as a “second chance” for RNAPII that managed to escape the first pause signal. As long as the escaped RNAPII can reach and transcribe the second TAR stem loop and be paused by it, the RNAPII will be able to be phosphorylated and continue transcribing, thus resulting in higher overall transactivation.

To test how efficient the TAR stem loop is at inducing PPP, we designed 5′-ΔUCU–WT-3′ double TAR constructs with either 149 nt or 42 nt linkers between the two stem loops (Figure 4C). If RNAPII can read through the ΔUCU stem loop, some might continue transcribing through the downstream WT TAR stem loop and then be paused and transactivated. Thus, if TAR-dependent PPP is absolute, only basal levels of luminescence will be observed. However, if the TAR-dependent PPP is leaky, some level of luminescence will be measured. Furthermore, the results from section 3.1 suggest that for an unphosphorylated RNAPII, the level of transactivation is proportionate to the number of nucleotides it has to transcribe, thus we would expect this behavior to be length-dependent. We found that all 5′-ΔUCU–WT-3′ double TAR constructs had lower levels of transactivation than the single WT TAR construct, consistent with the hypothesis that TAR is not an absolute pause signal. We also found that this behavior was length-dependent as predicted, suggesting that unphosphorylated RNAPII can read through the TAR stem loop and continue transcribing (Figure 4D). To ensure that the conclusions are not sequence dependent, we repeated the experiment with a different linker sequence. As was the case in Section 3.1, the results were only sequence dependent in the sense that the absolute levels of transactivation were different, but the same length-dependent phenomenon was observed.

### Induction of PPP Is Not Unique to the TAR Stem Loop

To investigate whether the observations were unique to the TAR stem loop, we replaced the ΔUCU stem loop in the 5′-ΔUCU–WT-3′ double TAR system with either the Rev response element (RRE) stem loop or the reversed TAR stem loop. The latter stem loop is constructed by inversing the order of the nucleotides such that the bases originally at the 5′ end are now at the 3′ end of the stem loop (Figure 5A). As in the case of the ΔUCU-WT construct, the 42 bp linker versions of both new double TAR constructs gave higher signals than the 149 bp linker versions, supporting the conclusion that all three stem loops hinder but do not completely pause RNAPII (Figure 5B). Interestingly, when the 42 nt linker constructs were compared to the 100nt Linker-TAR construct, the former constructs gave higher signals (Figure 5B) even though the number of nucleotides preceding TAR was similar in all the constructs (around 100 nt). This suggests that the stem loops are in fact promoting increased RNAPII processivity above the basal level, although we cannot determine a mechanism without further experiments. One potential hypothesis is that the stem loops are able to recruit either Tat:SEC at a level that is low but above baseline, or non-specific binding host factors that could then phosphorylate RNAPII.

**Figure 5.**
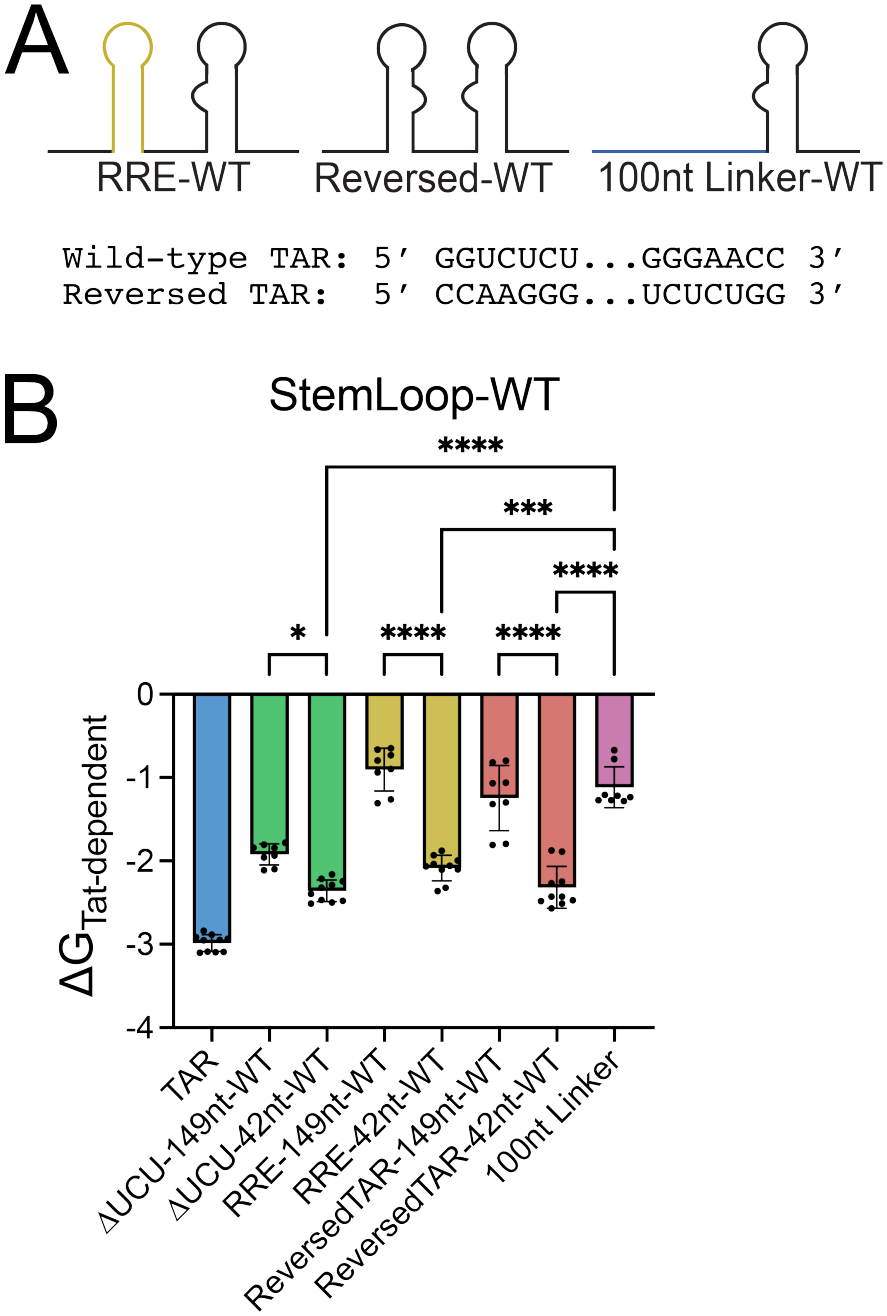
Stem loops other than TAR were also able to hinder RNAPII. (**a**) Schematic showing the two other stem loops and 100 nt linker constructs tested. The representative comparison between the wild-type TAR and reversed TAR stem loops is shown to illustrate how the latter was derived. (**b**) Differences between the pairs of double TAR constructs as well as with the linear 100 nt linker before TAR construct are shown. Data are mean ± s.d. from at least three independent experiments. Statistical significance between constructs was determined using mixed-effects analysis (REML). * p < 0.05, *** p < 0.001, **** p < 0.0001.

## Discussion

While the protein factor and nucleosome contributions to metazoan PPP have long been defined, the RNA determinants of PPP in the context of HIV genome replication have remained uncertain. In this study we leveraged a quantitative, cell-based Tat-dependent dual luciferase system to dissect these determinants in the context of the HIV-1 LTR (Figure 1B,C). Our results indicate that newly discovered SPS motif makes at best a minor contribution to pausing in this system, though the homology to the native TAR sequence remains intriguing. In many of our experiments we varied the sequence context, which generally had a global effect on transactivation activity but did not disrupt the patterns of relative activity on which we base our mechanistic conclusions. Overall, RNA secondary structure seems to be the dominant feature read by the early elongation complex.

The starting point for this conclusion is the behavior of RNAPII in the absence of any structure at all. By inserting unstructured linkers of increasing length between the TSS and the TAR–FLuc ORF, we found that reporter signal declined proportionally to linker length, with a measurable drop apparent at only 50 nt and a progressive loss out to 400 nt (Figure 2B). The simplest interpretation is that Ser2-unphosphorylated Pol II is intrinsically unprocessive: having initiated, it has a finite probability per nucleotide of stalling or dissociating from the template, and the further it must travel before TAR folds and Tat:SEC can be recruited, the fewer polymerases are activated. This is not pausing in the sense of a discrete, signal-encoded arrest, but a baseline attrition against which any sequence- or structure-specific effect must be measured. That the same pattern was reproduced with an independent, unstructured linker sequence (Figure 2C), differing in absolute magnitude but not in trend, argues that the effect is a property of the unactivated polymerase rather than of any particular nucleotide composition. It also establishes a practical constraint on the design of promoter-proximal reporter experiments: because length itself is a variable, constructs that differ in the position of an element relative to the TSS cannot be compared without nucleotide-matched controls, a requirement we imposed on all subsequent experiments.

Against this baseline, the contribution of the recently described metazoan 18-nt super pause sequence is real but modest, and strikingly position-dependent. When the SPS, or extended cognate TAR sequence, was placed downstream of the TAR stem loop, the transactivation activity was indistinguishable from TAR alone (Figure 3B). When 16 nt of SPS was placed upstream of TAR, signal fell relative to both a scrambled-composition control and an unrelated-sequence control, and this difference persisted when the constructs were length-matched by the addition of 34 nt upstream of the motif (Figure 3C,D). Because the readout of our assay inverts depending on where the pause occurs, a pause before TAR prevents Tat:SEC recruitment and lowers signal, whereas a pause at TAR is a prerequisite for rescue and raises it, this asymmetry is informative rather than contradictory. Upstream of TAR, the SPS acts as an un-rescuable roadblock, and its effect is directly visible. Downstream, any pausing it imposes falls on polymerases that have already been Ser2-phosphorylated, and, as we show below, activated Pol II is largely indifferent to such signals. In addition, any residual contribution would be superimposed on the much larger TAR-dependent effect and is likely to fall below the resolution of a luminescence readout. We therefore regard the downstream result as uninformative about the intrinsic pausing strength of the motif rather than as evidence against it. Taken together with the homology between the −4 to +3 region of the SPS and the lower stem of TAR, and the shared requirement for an incoming guanosine at +1, these data are consistent with the SPS and TAR engaging a common feature of the RNAPII active site, while indicating that in the LTR context the sequence motif alone accounts for only a small fraction of the pausing that TAR imposes.

The tandem stem loop constructs address a question that the single-element experiments cannot: whether TAR acts on the polymerase once that polymerase has been released. The 5′-WT–ΔUCU-3′ construct gave signal comparable to WT TAR alone (Figure 4B), indicating that a ΔUCU stem loop placed downstream of a functional rescue element does not detectably impede the activated polymerase. Pausing at the LTR is therefore a one-way checkpoint in the strict sense: the structural feature that arrests the early elongation complex loses its power over the same complex after Ser2 phosphorylation of the CTD, NELF and DSIF. This is consistent with structural work showing that phosphorylation converts DSIF from a pause-stabilizing to an elongation-promoting factor and evicts NELF [36,37], and it implies that the relevant target of the TAR stem loop is not the polymerase core but the NELF/DSIF-bound paused state itself. Practically, it also means that a single successful Tat-mediated release is sufficient to commit a polymerase to full-length synthesis, which is precisely the property required of a switch that must convert a latent provirus into a productive one without further checkpoints.

The same constructs reveal that the checkpoint is leaky. The 5′-WT–WT-3′ construct gave higher signal than WT TAR alone, which we interpreted as a “second chance” effect: polymerases that read through the first stem loop without pausing remain unphosphorylated and can be captured by the second. The prediction that follows is that read-through should be directly measurable. This was borne out by the 5′-ΔUCU–WT-3′ constructs, in which the only route to signal is passage through a stem loop that cannot recruit Tat–SEC. All such constructs gave signal well above basal Tat-independent transcription, and, as expected from the length dependence established in Section 3.1, the 42 nt linker version exceeded the 149 nt version. Both results were reproduced with an independent linker sequence (Figure 4D). TAR is therefore a probabilistic, not absolute, pause signal. This has a direct bearing on the biology of latency. A checkpoint that arrests only a fraction of polymerases produces a low but non-zero rate of full-length transcription from an otherwise silent provirus, which is the stochastic source of Tat required to seed the positive feedback loop that drives reactivation. A leaky TAR provides a mechanistic basis for the noise-driven, bistable behavior that has been described for the HIV-1 LTR and suggests that the depth of latency is set in part by the read-through probability of a structured RNA element rather than by chromatin state alone.

Finally, the ability to hinder unactivated RNAPII processivity is not a property unique to TAR. Substituting the ΔUCU stem loop with either the RRE or a sequence-reversed TAR stem loop preserved both the pausing activity and its non-absolute character, with the 42 nt linker constructs again exceeding their 149 nt counterparts (Figure 5B). Since the reversed stem loop retains an approximately equivalent fold while abolishing the native sequence, this is strong evidence that the operative determinant is the duplex itself rather than the nucleotides composing it. An unexpected observation was that these 42 nt linker constructs gave higher signal than the 100 nt unstructured linker–TAR construct, despite a comparable number of transcribed nucleotides preceding the rescuing TAR element. One hypothesis is that structured RNA in the promoter-proximal window recruits host factors non-specifically and thereby raises the probability that a polymerase is phosphorylated and rendered processive. An alternative, and not mutually exclusive, possibility is that a stem loop shortens the effective single-stranded path through the RNA exit channel and so reduces the opportunity for backtracking during the vulnerable early window. Distinguishing these will require methods that report on polymerase position and composition directly.

That requirement defines the principal limitation of this work. A dual luciferase readout integrates every step from initiation through translation into a single endpoint measurement and cannot distinguish a polymerase that paused and was released from one that never paused, nor resolve where along the template an effect was exerted. We have mitigated this by relying on paired constructs that differ in one feature at a time, by matching nucleotide numbers, and by repeating key experiments with independent linker sequences, but the inferences remain indirect. Further validation experiments are also required to ensure that transcriptional and translational levels of the various constructs remain similar, while *in cellulo* chemical probing experiments will confirm that the constructs fold into the predicted secondary structures. The constructs are also episomal and transiently transfected, so the +1 nucleosome and the chromatin environment of an integrated provirus are absent; the contributions we measure are those of the RNA in isolation, which is the intended scope of the study but not the whole of the checkpoint. Nascent transcript sequencing with nucleotide resolution, or single-molecule assays on reconstituted early elongation complexes, would allow the read-through fraction inferred here to be measured directly and the proposed host factor recruitment to be tested.

With those caveats, a coherent picture emerges. The early elongation complex at the HIV-1 LTR is intrinsically fragile, losing polymerases steadily with distance from the TSS. A dedicated pause motif can add to that attrition but is not solely what holds the provirus. A folded duplex in the promoter-proximal window is, and it does so generically, probabilistically, and only until the polymerase is phosphorylated, after which the same structure is invisible to it. The lower stem of TAR is thus best understood not as a sequence-encoded instruction but as a structural obstacle positioned where it can be read by a vulnerable polymerase and bypassed by a committed one, an arrangement that explains both the stability of latency and the speed with which it can be broken. Taken together these results identify the structural integrity of the TAR stem, rather than any motif within it, as the feature on which the viral promotor proximal pausing checkpoint depends.

## Materials and Methods

### Molecular Cloning

Mutants were constructed using either overlapping primers with the desired mutations or as an insertion fragment with regions of homology at either end with the vector backbone (Table S1). Both insert and vector fragments were generated using PCR. Each PCR reaction (50 µL) contained 25 µL 2× RepliQa Master Mix (QuantaBio), 23 µL H2O, 1 µL of template and 0.5 µL of each 100 µM primer. The fragments (insert and vector) were assembled in a Gibson Assembly reaction (4 µL) containing 2 µL 2× HiFi DNA Assembly Master Mix (NEB), 1 µL of the insert and 1 µL of the vector backbone (12.5 ng). The final constructs were transformed into NEB 5-alpha competent cells (NEB). Following overnight incubation at 37 °C, single colonies were picked and inoculated in 2.5 mL of LB media with 2.5 µL of carbenicillin, before the plasmids were extracted using a Mini-prep kit (QIAGEN) and sent for sequencing.

### Mammalian Cell Culture

HEK293T cells were cultured in Dulbecco’s modified Eagle medium (DMEM) supplemented with 10% fetal bovine serum, 1% Anti-Anti and 1% non-essential amino acids at 37 °C and 5% CO2.

### TAR–Tat transactivation dual luciferase assay

150,000 cells were plated per well in a 12-well plate. 24 h post-plating, cells were transfected using polyethylenimine (PEI) with a transfection mixture containing 125 ng pTAR-FLuc reporter plasmid, 10 ng RLuc control plasmid, ± 20 ng pTat expression plasmid and pIL2 filler DNA plasmid to a total of 685 ng of DNA per well. 24 h post-transfection, media was exchanged and 48 h post-transfection, cells were lysed with 250 µL of passive lysis buffer (Promega) and incubated for 15 min at room temperature. The substrates for FLuc and RLuc were then added in order and the corresponding luminescence measured. The assay was repeated at least three times for all mutants on independent days.

### ΔG_Tat-dependent_ calculation

This is the term calculated for all dual luciferase experiments. This term describes the level of transactivation due to Tat-dependent recruitment of the super-elongation complex. Calculating this value takes into account a normalization for transfection efficiency, as well as subtraction of the basal level of transcription for each individual construct (the Tat-independent component). The derivation of this term is described in greater detail in Ken et al. [26]; here we briefly describe the arithmetic for calculating this term as well as the necessary assumptions. The interaction between TAR and Tat:SEC as well as the downstream steps can be modelled using the below rate equation:

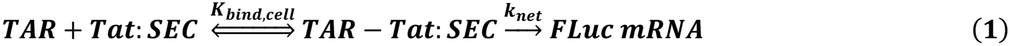

The luminescence due to the FLuc protein (F) for a specific construct, *i*, can be represented by:

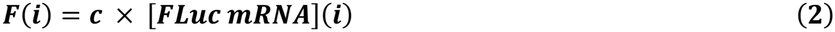

The rate of FLuc mRNA production as a function of time is given by:

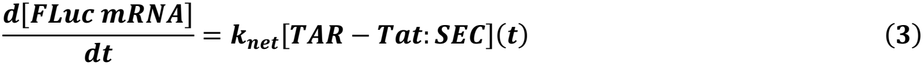

Assuming the binding event between Tat and TAR is not rate-limiting, we can apply the steady state approximation and derive an equation relating the [TAR-Tat:SEC] ternary complex with K_bind,cell_.

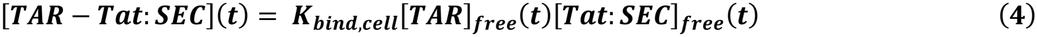

We also assume that the free concentrations of TAR and Tat:SEC is approximately equal to their total concentrations.

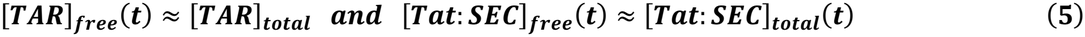

Substituting equations (4) and (5) into (3) and integrating with respect to time, we get:

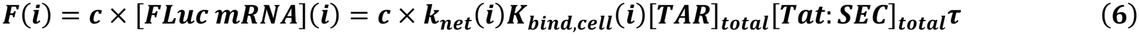

To normalize for transfection efficiency, we introduced a plasmid encoding *Renilla* luciferase (RLuc). Since RLuc is under the control of a CMV promoter and not TAR, its concentration is not dependent on TAR and Tat:SEC. The luminescence due to the RLuc protein (R) for a specific construct, *i*, can be represented by:

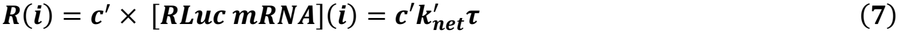

Provided that the ratio *k*_*net*_/*k*^’^_*net*_ is constant across TAR constructs, the ratio of the RLuc normalized FLuc signal for a construct *i* is:

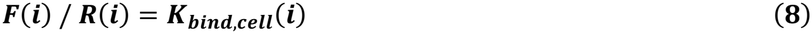

Taking into account Tat-independent transcription (i.e. basal levels of transcription) we arrive at the following equation:

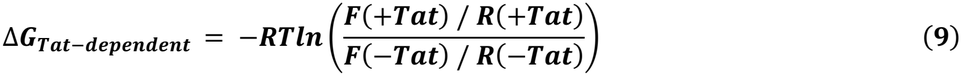

with R being the ideal gas constant with value **1**. **98** × **10**^−**3**^ ***kcal mol***^−**1**^***K***^−**1**^ and T being the temperature at **310 *K***. Δ***G_Tat_***_–***dependent***_ has units ***kcal mol***^−**1**^.

### Statistical analysis

Data is expressed as the mean standard deviation (SD). Statistical analyses were conducted in GraphPad Prism 11.0.2 (GraphPad Software, Boston, MA, USA). Construct comparisons were completed through either one-way repeated-measures analysis of variance (ANOVA) or mixed-effects analysis (REML) with Geisser-Greenhouse correction, followed by Tukey’s multiple comparisons test. Significance levels are indicated by *P < 0.05, **P < 0.01, ***P < 0.001, ****P < 0.0001; ns, not significant.

## Supplementary Materials

Table S1: Table-S1_Sequences.xlsx.

## Author Contributions

Conceptualization, S.Y.W.G. and M.K.; methodology, S.Y.W.G. and M.K.; validation, S.Y.W.G. and T.K.; formal analysis, S.Y.W.G. and T.K.; investigation, S.Y.W.G. and T.K.; writing, S.Y.W.G. and M.K.; visualization, S.Y.W.G. and M.K.; supervision, M.K.; funding acquisition, M.K. All authors have read and agreed to the published version of the manuscript.

## Data Availability Statement

All the raw data in this manuscript can be found publicly on our Github repository Guo-HIV-PPP-2026: https://github.com/Ken-Lab-ScrippsResearch/Guo-HIV-PPP-2026

## Acknowledgments

We thank Prof. Hashim Al-Hashimi of Columbia University for the original TAR-FLuc plasmid we built our plasmids from in this study. We thank Julia Polay for administrative support. During the preparation of this manuscript, the authors used Claude Opus 5.0 for the purposes of text editing and reference verification. The authors have reviewed and edited the output and take full responsibility for the content of this publication.

